# Human neuraminidase effects on LFA-1–ICAM-1 adhesion

**DOI:** 10.64898/2026.11.27.769750

**Authors:** Yue Fan, Benjamin A.R. Bekkema, Vaidehi Chavda, Mostafa Radwan, Elisa Garcia Carvajal, Christopher W. Cairo

**Affiliations:** Department of Chemistry, University of Alberta, Edmonton Alberta, T6G 2G2, CANADA

## Abstract

Sialic acid is a crucial monosaccharide in mammalian glycosylation and commonly serves as the terminal residue on glycoproteins and glycolipids. As a key regulation site in glycosylation, it plays an essential role in modulating cell-cell interactions and signaling. Human neuraminidase (hNEU) enzyme modulates glycosylation by cleaving the terminal sialic acid residues from glycoconjugates and are involved in various biological processes. The hNEU family comprises four distinct isoenzyme members with diverse functions. In this study, we investigated the roles of individual hNEU isoenzymes in inflammatory responses, specifically in LFA-1 mediated leukocyte adhesion, employing selective inhibitors of hNEU. Our findings demonstrate that hNEU isoenzymes act as negative regulators of LFA-1 adhesion in leukocytes during inflammation. While hNEU3 has a selective effect on static adhesion, hNEU1 and hNEU4 regulate both static and activated states. These results suggest that targeting specific hNEU isoenzymes could serve as a potential therapeutic strategy for anti-inflammation treatments.

## Introduction

Recent studies have provided substantial evidence that inflammation serves as a trigger for various diseases, including obesity, bowel disease, atherosclerosis, and cancer.^1–3^ However, this does not imply all instances of inflammation lead to acute diseases. It is primarily uncontrolled or prolonged inflammation that contributes to pathological outcomes.^1^ When inflammation occurs, it initiates inflammatory responses, including a critical process known as leukocyte recruitment, or leukocyte adhesion cascade. This process consists of four main steps: capture, rolling, firm adhesion, and extravasation.

The capture and slow rolling phases are mediated by selectins and their respective ligands, such as L-selectins, E-selectins, P-selectins, and PSGL-1 (P-selectin glycoprotein ligand 1).^4^ During leukocyte rolling, chemokines activate integrins that facilitate firm adhesion and arrest leukocytes instantaneously, followed by extravasation.^5^ A crucial integrin involved in firm adhesion is LFA-1 (lymphocyte function-associated antigen 1) and its ligand ICAM-1 (intercellular adhesion molecule 1). LFA-1 is a glycoprotein expressed on leukocytes, and modulating its glycosylation is an efficient mechanism for regulating inflammatory responses.^6^ Glycosylation can be modulated either directly on glycoprotein receptors or via glycolipids in membrane microdomains.^7^

In the glycosylation process, sialic acid (N-acetylneuraminic acid, Neu5Ac) often serves as the terminal residue to modify proteins or lipids, and its modulation is implicated in various biological regulation pathways. The addition and removal of sialic acid residues are catalyzed by two opposing types of enzymes: sialyltransferases, which transfer sialic acids, and neuraminidases remove them. Humans express four isoenzymes of neuraminidase enzymes (hNEU): these are: NEU1, NEU2, NEU3 and NEU4.^8^ These enzymes have a variety of proposed roles including in malignancy, oncogenesis, inflammation, and adhesion.^9–11^ Our group has found that hNEU can affect integrin-mediated cell migration, transmigration, and static-adhesion.^7,12–14^ In previous work we tested the role of exogenous hNEU3 enzymes to modulate LFA-1 adhesion, and we observed that the enzyme was a negative regulator.^7^ In this study, we aim to present the effects of other hNEU isoenzymes on LFA-1-ICAM-1 adhesion employing selective inhibitors for hNEU isoenzymes.

Currently, there are three commercial inhibitors for NEU: DANA (2-deoxy-2,3-didehydro-*N*-acetyl neuraminic acid), ZAN (zanamivir), and OC (oseltamivir carboxylate). DANA is the most widely used inhibitor for NEU, while ZAN and OC are primarily employed as anti-influenza drugs for viral NEU.^15^ However, these inhibitors exhibit non-selective inhibition of hNEU isoenzymes, which limits the ability to study the roles of specific hNEU isoenzymes.^16^ Thus, to address this limitation, our group has developed highly selective inhibitors: CG33300 for hNEU1, CR96300 for hNEU3, and CY16600 for hNEU4. These highly selective inhibitors provide an effective platform for directly investigating the roles of native hNEU isoenzymes in vitro cell culture models. In this study, we examined the effects of hNEU on LFA-1-ICAM-1 adhesion in both a T cell model and peripheral blood mononuclear cell (PBMC) model. Our findings demonstrated that hNEU3 negatively regulates the static adhesion of LFA-1-ICAM-1, while hNEU1 and hNEU4 act as negative regulators of both activated and static adhesion. These results suggest that hNEU play inhibitory roles in LFA-1 mediated adhesion during leukocyte recruitment, indicating their potential as therapeutic targets for modulating inflammatory responses.

## Results & Discussion

### Measurement of LFA-1–ICAM-1 adhesion by cytometry

In order to study the effects of hNEU on LFA-1–mediated adhesion, we employed an in vitro cytometry assay.^7,17^ Fluorescent carboxylate microspheres were labelled with recombinant ICAM-1 and binding to cells was determined by flow cytometry. In order to activate LFA-1 adhesion, we tested treatment of cells with phorbol 12-myristate 13-acetate (PMA) or MgCl_2_.^17,18^ PMA is a protein kinase C activator, which may stimulate multiple pathways in immune cells. Divalent metal ions are thought to activate LFA-1 via binding to the metal ion dependent adhesion sites (MIDAS) in the I domain of the CD18 subunit.^18,19^ As expected, both conditions activated LFA-1–ICAM-1 adhesion (**Figure 1**). We found that PMA treatment could enhance adhesion, however this effect was also sensitive to the time of incubation and required the use of DMSO (**Figure 1a**). A comparison of MgCl_2_ and PMA treatment found that DMSO alone had a significant effect on adhesion while both activation conditions gave similar increases in adhesion relative to controls (**Figure 1b**). Based on these results, we proceeded to investigate effects on LFA-1–ICAM-1 adhesion in vitro with MgCl_2_ activation.

**Figure 1:**
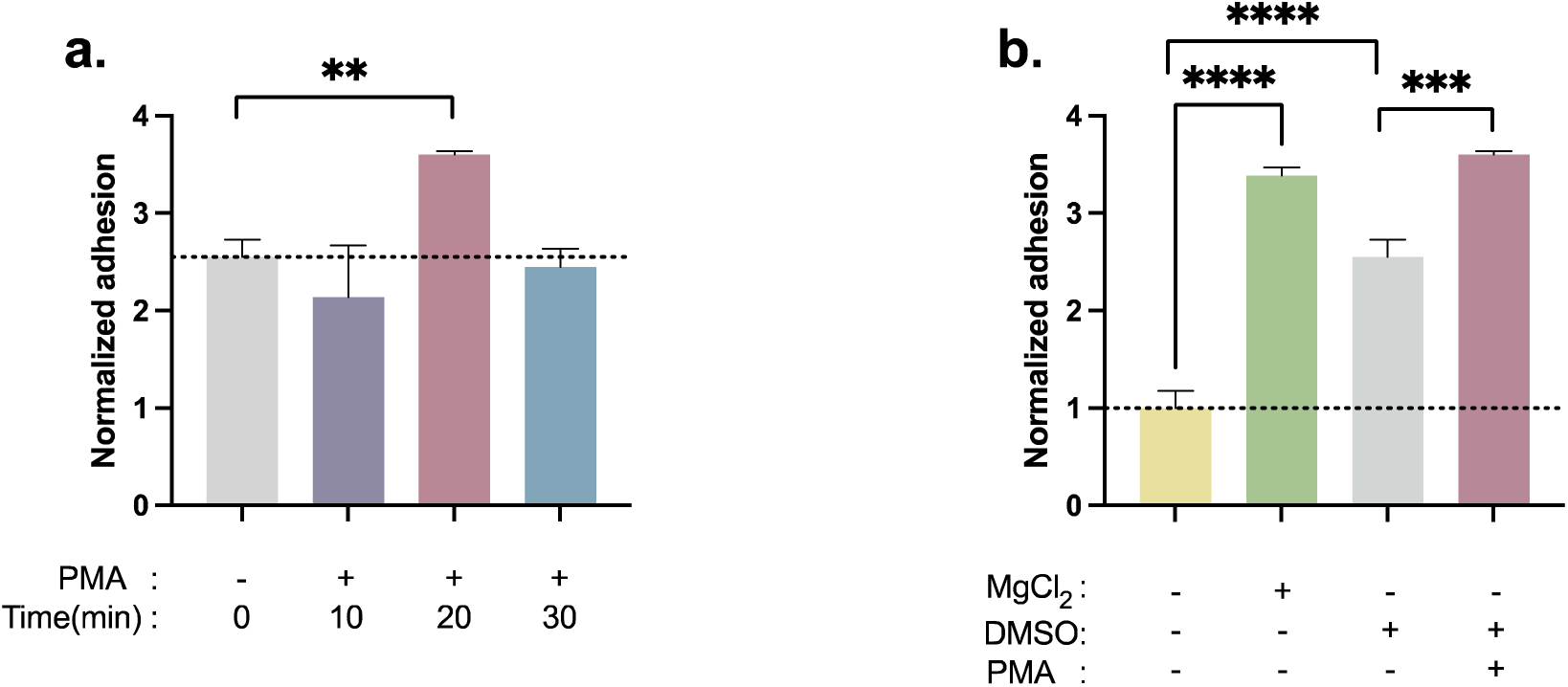
Activation conditions for LFA-1–ICAM-1 adhesion. (**a**) Jurkat cells were treated with PMA (200 ng mL^-1^, in 0.04% DMSO at 37 °C) for 10, 20, or 30 min followed by incubation with ICAM-1 beads for another 30 min. (**b**) Jurkat cells were treated with MgCl_2_ (2 mM at 20 °C for 15 min) or PMA (200 ng mL^-1^, in 0.04% DMSO at 37 °C) for 20 min; followed by incubation with ICAM-1 beads for another 30 min at 37 °C. Adhesion of beads was determined by flow cytometry, and is represented as the mean of 3 replicates for each treatment, error bars shown are for the standard deviation. Data were compared by one-way ANOVA and Student’s t-test ( **, p ≤ 0.005; ***, p ≤ 0.0005; ****, p < 0.0001).

### LFA-1–ICAM-1 adhesion is suppressed by native hNEU activity

With an adhesion assay in place, we proceeded to test pharmacological agents that could reveal a role for natively expressed hNEU in regulating LFA-1 adhesion. We have previously reported the design and synthesis of isoenzyme-selective hNEU inhibitors.^20–23^ For the current study, we selected representative inhibitors selective for NEU1, NEU3, and NEU4 isoenzymes. Compounds are referred to here based on compound numbers, selectivity was determined based on relative IC_50_ of the target and the next-best isoenzyme, and compound structures are provided in **Scheme S1**. Among these we included: CG33300, a NEU1 inhibitor (*K_i_* = 53 nM, 330-fold selective)^22^; CR96300, a NEU3 inhibitor (*K_i_* = 120 nM, >500-fold selective)^23^; and CY16600, a NEU4 inhibitor (*K_i_* = 30 nM, 500-fold selective).^21^ We also included compounds that are known or proposed to inhibit hNEU, these were: 2-deoxy-2,3-didehydro-*N*-acetyl neuraminic acid (DANA; a pan-selective inhibitor with IC_50_ of 2-25 μM for hNEU); zanamivir (ZAN; IC_50_ of 1-26 μM for NEU2, NEU3, and NEU4); and oseltamivir carboxylate (OC; IC_50_ > 500 μM for NEU1-4).^24^ This panel of compounds presents a range of activity and selectivity for native hNEU isoenzymes.

We proceeded to test the effects of these inhibitors in the LFA-1–ICAM-1 adhesion assay (**Figure 2**). We treated a cultured T cell model (Jurkat) with inhibitors (100 μM), cells were either untreated or activated by treatment with MgCl_2_ as indicated. Adhesion of cells was compared to controls for a *resting* (MgCl_2_ / inhibitor; -/- vs. -/+) or *activated* (MgCl_2_ / inhibitor; +/- vs. +/+) state in the absence and presence of each inhibitor (for a summary see **Table 1**). We first tested isoenzyme-selective inhibitors for hNEU. Selective inhibitors of NEU1 (CG33300) and NEU4 (CY16600) showed significant enhancement of adhesion in both resting and activated cells (**Figure 2a**, **2c**). However, an inhibitor of NEU3 (CR96300) only enhanced adhesion of resting cells (**Figure 2b**). These results agree with experiments that found exogenous hNEU3 enzyme activity inhibited LFA-1 adhesion.^7^ We next tested the effect of commercially available inhibitors with broader specificity for hNEU enzymes. The viral NEU inhibitor, ZAN, activated adhesion in both resting and activated cells (**Figure 2d**). In contrast, DANA and OC had no significant effects on adhesion for resting or activated cells (**Figure 2e**, **2f**).

**Figure 2:**
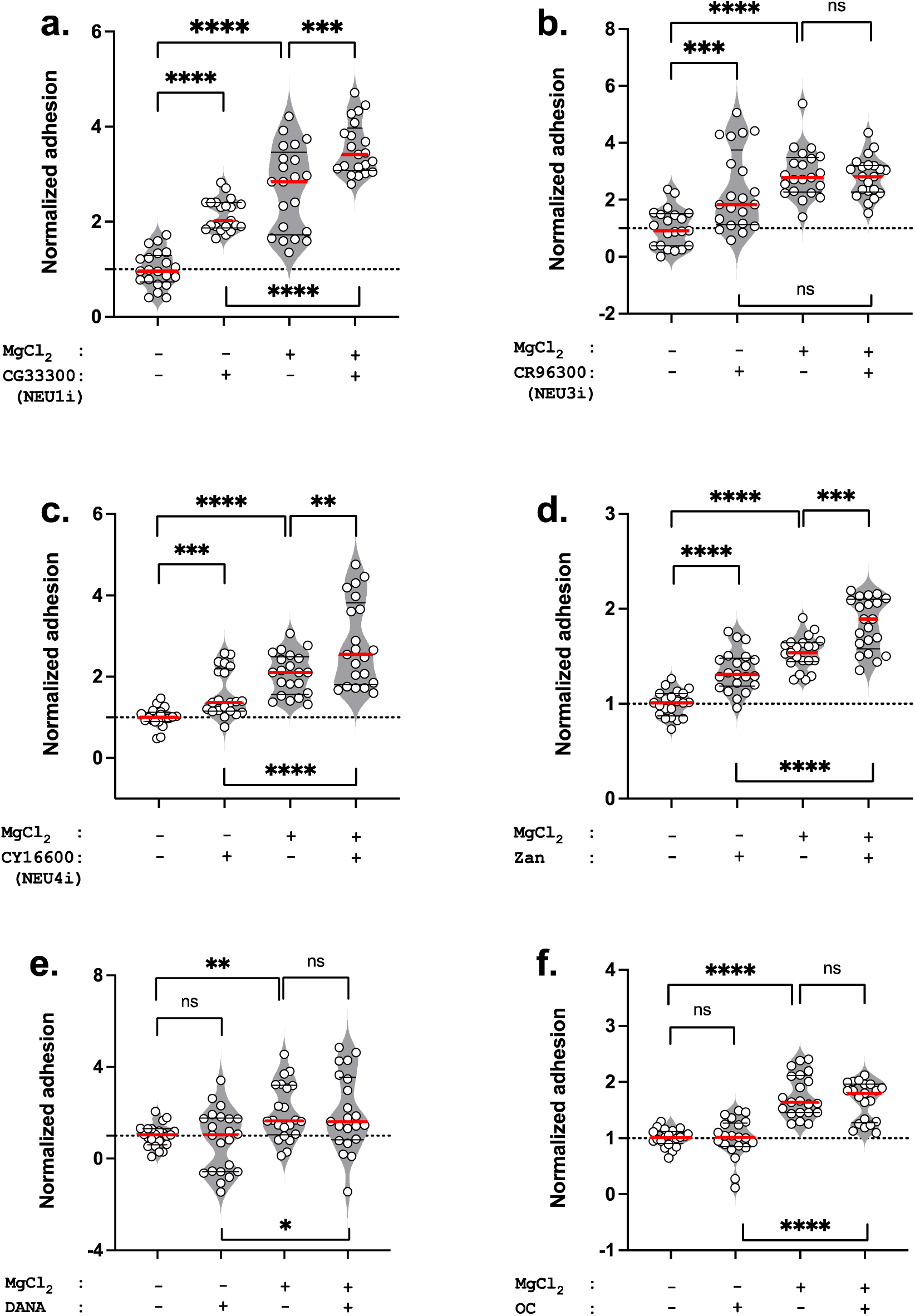
The effect of NEU inhibitor treatment on LFA-1–ICAM-1 adhesion. Cells were treated with inhibitors as indicated (100 µM at 37 °C for 3 hrs), followed by activation where indicated (2 mM Mg^2+^, 20 °C for 15 min). Inhibitors were (**a**) CG33300 (NEU1i), (**b**) CG96300 (NEU3i), (**c**) CY16600 (NEU4i), (**d**) Zanamivir, (**e**) DANA, and (**f**) OC. Adhesion was then determined by incubation with ICAM-1 beads (30 min at 37 °C) and analysis by cytometry (21 replicates for each concentration over 3 experiments.) Results were normalized and compared to untreated controls (dashed line) by one-way ANOVA and Student’s t-test (*, p ≤ 0.05; **, p ≤ 0.005; ***, p ≤ 0.0005; ****, p ≤ 0.0001). The mean of each condition is shown by a red line, and error bars shown are standard deviation.

**Table 1:** Summary of the effects of hNEU inhibitors on LFA-1–ICAM-1 adhesion.

|  | ***Inhibitor*** | **CG33300** | **CR96300** | **CY16600** | **Zan** | **DANA** | **OC** |
|  | ***Target<sup>†</sup>*** | **NEU1** | **NEU3** | **NEU4** | **NEU1/3** | **NEU1/2/3/4** | **na** |
|---|---|---|---|---|---|---|---|
| ***Condition*** |  |  |  |  |  |  |  |
| *Resting* |  | **** | *** | *** | **** | ns | ns |
| *Activated* |  | *** | ns | ** | *** | ns | ns |

*†,* Enzymatic target of each inhibitor is given based on in vitro inhibition data.<sup>24</sup> *p* values from a ANOVA or Student’s t test are indicated from the data shown in Figure 2 for *resting* (comparing control [-/-] to inhibitor alone [-/+]) and *activated* (comparing activated [+/-] to activated with inhibitor [+/+]) conditions.

These results suggest that both potency and selectivity of hNEU inhibitors play a role in their effects on adhesion. Selective inhibitors of NEU1, NEU3, and NEU4 all enhanced LFA-1 adhesion resting cells (CG333000, CR96300, and CY16600). ZAN, which has mixed activity for NEU1 and NEU3 had a similar effect to NEU1 and NEU3 inhibitors; however, the pan-selective inhibitor DANA had no effect on resting cells. Selective compounds also provided an enhancement of adhesion in activated cells (**Figure 2a-d**). Compounds with lower potency and selectivity (DANA, OC) had no detectable effect on activated cells. Since this experiment was designed to screen multiple inhibitors, we did not test a range of concentrations.

To confirm the specificity of NEU3 effects on LFA-1–mediated adhesion, we generated Jurkat clones with reduced NEU3 expression. The knockdown (KD) clones were produced by transient transfection of a plasmid carrying CRISPR-Cas9 and two sgRNA designed to delete NEU3 from the first and last exons.^25–27^ We identified a clone with significantly reduced NEU3 expression as confirmed by western blotting (see Supporting Information). Experiments using the NEU3 KD cells in the LFA-1–ICAM-1 adhesion assay showed reduced adhesion for these cells, in contrast to the inhibitor results above. Further analysis of the NEU3 KD cells revealed that these cells have significantly reduced expression of LFA-1; therefore, we conclude that extensive KD of NEU3 interferes with LFA-1 trafficking to the membrane, preventing determination of its effect on LFA-1 adhesion. We note that NEU3 has previously been found to affect integrin transport.^28,29^ Pharmacological inhibition is more transient and may allow for detection of more short-term effects of NEU3. We next tested the dose-dependent effects of the most active compounds.

We designed a modified experiment to compare the selective inhibitors CG33300, CR96300, and CY16600 over a range of concentrations (10 – 500 µM, **Figure 3**). For this study, cells were untreated (resting) and adhesion was measured using the same protocol as above after treatment with inhibitors at the indicated concentrations. The hNEU1 inhibitor, CG33300 had its maximal effect at 50 – 100 μM, and at higher concentrations (> 200 μM) appeared to return to the untreated control (**Figure 3a**). The hNEU3 inhibitor CR96300 reached a maximal increase in adhesion at 100 μM, which was sustained at higher concentrations up to 500 μM (**Figure 3b**). Compound CY16600, a hNEU4 inhibitor, followed a similar pattern to the hNEU1 inhibitor with a maximum at 50 – 100 μM (**Figure 3c**). Based on these results, we concluded that native NEU1, NEU3, and NEU4 activity negatively regulates LFA-1 adhesion and therefore competitive inhibitors enhance LFA-1 adhesion. The effect is saturable in the case of NEU3 inhibitors; however, NEU1 and NEU4 inhibitors only have an effect over a narrow concentration range. Considering that inhibitors of hNEU had a significant effect on LFA-1 adhesion, we proceeded to test if these compounds had any effect on cellular glycosylation of cells.

**Figure 3:**
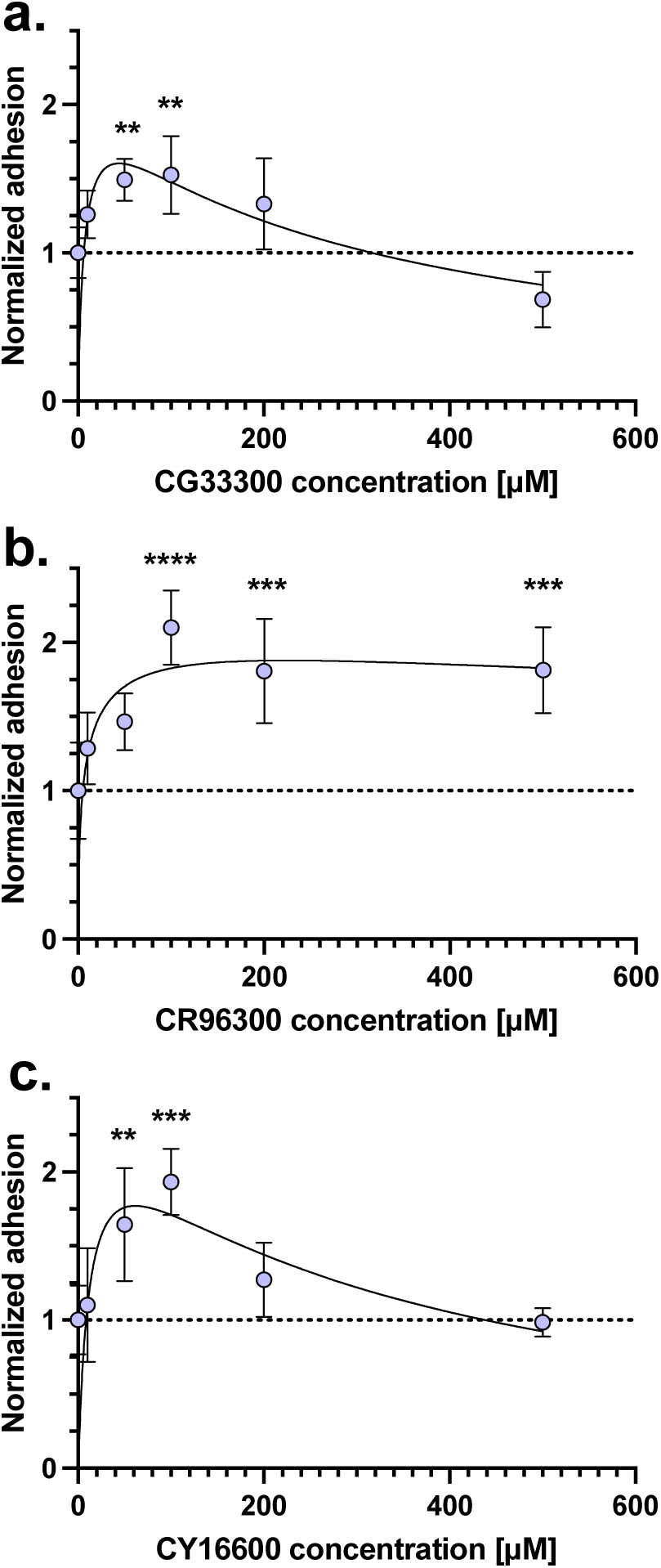
Dose-dependent effects of hNEU inhibitors on LFA-1–ICAM-1 adhesion. Cells were treated with inhibitors at the indicated concentrations (37 °C for 3 hrs. Inhibitors were (**a**) CG33300 (NEU1i), (**b**) CG96300 (NEU3i), or (**c**) CY16600 (NEU4i). Adhesion was then determined by incubation with ICAM-1 beads (30 min at 37 °C) and analysis by cytometry (5 replicates for each concentration.) Results were normalized and compared to untreated controls (dashed line) by one-way ANOVA (**, p ≤ 0.005; ***, p ≤ 0.0005; ****, p < 0.0001). Error bars are shown as standard deviation, and the data were fit to a Lognormal distribution to guide the eye.

### Cellular glycosylation is altered by treatment with inhibitors of human NEU

To analyze the effect of human neuraminidase inhibitors on cellular glycosylation, we used lectin staining analyzed by cytometry. Cells were stained with fluorophore-conjugated lectins di CBM40 (diCBM40-Alexa Fluor647; which binds α2-3 and α2-6 linked sialic acids)^30^ and the peanut agglutinin (PNA-Alexa Fluor647; which binds galactose).^31^ As a positive control we treated cells with NanI, a neuraminidase from *Clostridium perfringens* which can cleave terminal sialic acid residues in α2-3, α2-6, and α2-8 linkages from glycoproteins and glycolipids.^32^ As expected, NanI treatment of cells significantly reduced diCBM40 staining, indicating that sialic acid residues were removed. This same treatment gave a substantial increase in PNA staining, consistent with sialidase activity revealing Gal (galactose) binding sites (**Figure 4**). All NEU inhibitors tested resulted in increased diCBM40 staining, with the NEU4 inhibitor showing an almost 4-fold increase. After PNA treatment, all inhibitors except OC showed a small reduction in staining.

**Figure 4:**
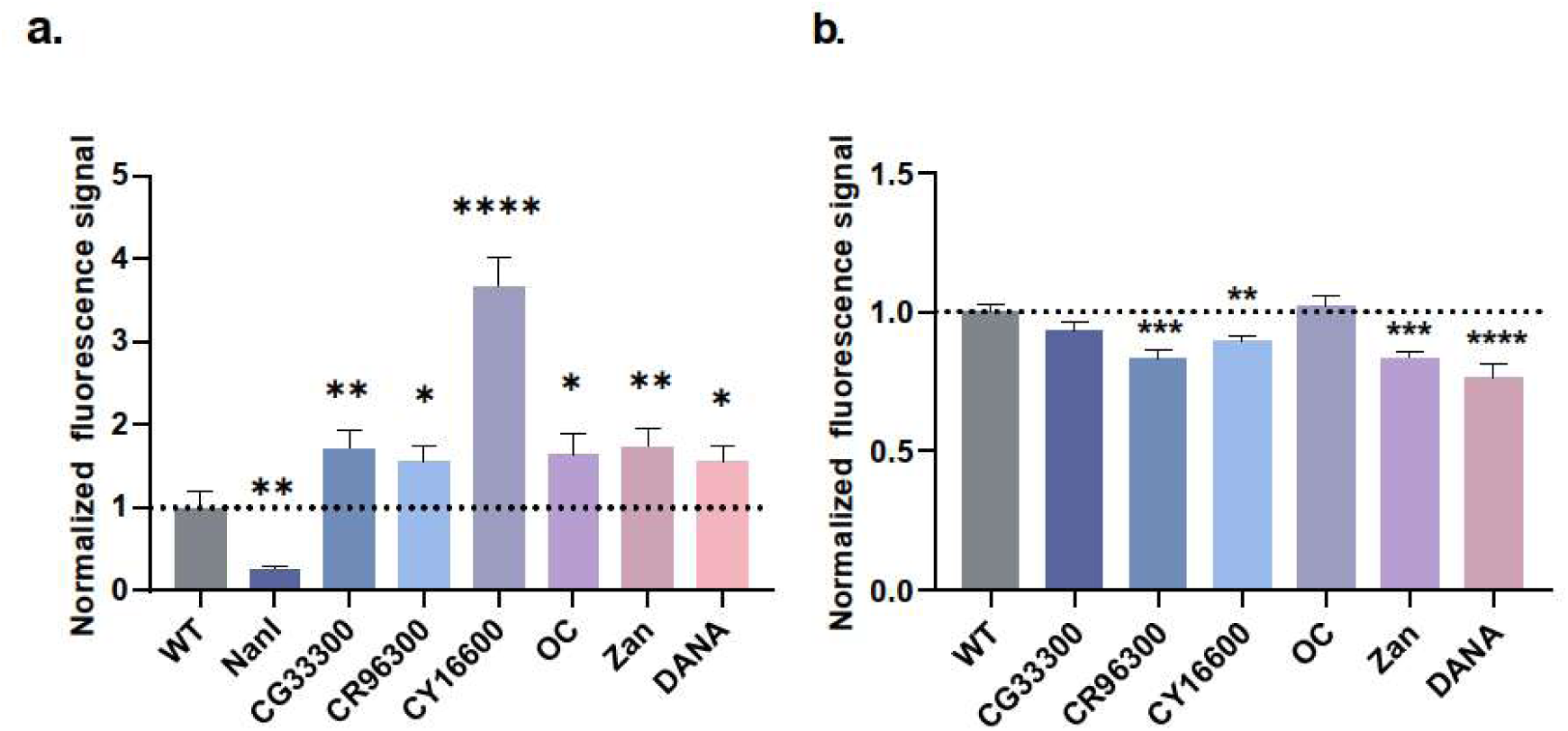
Effect of NEU inhibitor treatment on cell glycosylation. Jurkat cells were treated as indicated (16.8U of NanI (2 hrs) or inhibitors at 100 µM for 3 hrs at 37 °C) and then stained with (**a**) diCBM40-Alexa Fluor647 or (**b**) PNA-Alexa Fluor647 (30 min on ice). Staining was determined by flow cytometry. Results were normalized and compared to untreated controls (dashed line) using a ANOVA (*, p ≤ 0.05; **, p ≤ 0.005; ***, p ≤ 0.0005; ****, p < 0.0001). The mean of three replicates is shown for each point, and error bars are standard deviation (SD). PNA staining of NanI treated cells gave significantly higher staining (70-fold; Student’s t-test, p < 0.0001) but is excluded for clarity.

The lectin staining results are consistent with native hNEU activity being involved in turnover of membrane glycans, and support that the activity of the inhibitors is due to inhibition of this turnover.^33–35^ Our staining protocol used intact cells and lectin conjugate staining (30 min on ice), which should primarily detect extracellular glycans. In the absence of hNEU activity, both staining conditions should have shown little or no change. The large difference in diCBM40 staining after NEU4 inhibitor treatment may indicate that this enzyme is substantially more active than the other isoenzymes in this condition. Furthermore, the adhesion data indicated that OC had no effect on LFA-1 adhesion while this compound did alter diCBM40 staining. This may indicate that there are specific sialoside targets of hNEU which affect LFA-1 adhesion, rather than this being a general effect. Finally, we note that the inhibitors may be cell permeable and could block lysosomal enzyme activity; although many of these compounds are expected to have relatively low log P values.^23,36^

### Interaction of NHE1 inhibitors with LFA-1–ICAM-1 adhesion and hNEU

After establishing that hNEU inhibitors could modulate LFA-1 adhesion, we attempted to gain more mechanistic insight into this effect by testing additional conditions in our adhesion assay (**Figure 5**). We first confirmed that the assay is detecting LFA-1–mediated adhesion by confirming that a blocking antibody, TS1/22, inhibited adhesion after activation with MgCl_2_.^19^ To lend further support that we are detecting LFA-1 adhesion, we tested the small molecule inhibitor BIRT377, an allosteric inhibitor that blocks the high-affinity conformation of LFA-1.^37,38^ Due to the hydrophobic nature of this compound, it was dissolved with a low concentration of DMSO.^38^ Comparing BIRT377 treatment with vehicle controls confirmed that the compound blocked LFA-1 adhesion after cell activation with MgCl_2_. These experiments validate the adhesion assay is specific for LFA-1–mediated adhesion.

**Figure 5:**
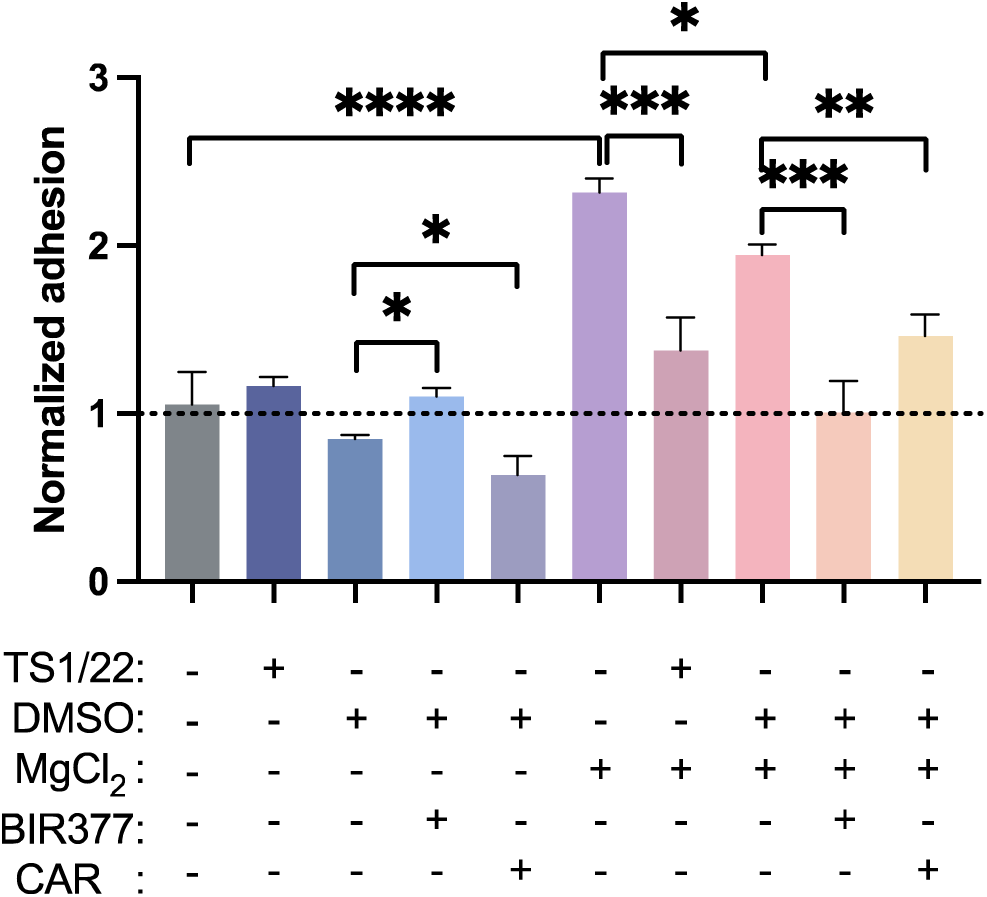
The effect of LFA-1 and NHE-1 inhibitors on adhesion. Jurkat cell adhesion to ICAM-1 coated beads was determined by flow cytometry after cells were treated with the indicated treatments: TS1/22 (3.6 µg mL^-1^), BIRT377 (10 µM), CAR (200 nM), and DMSO (0.01%). Where indicated, cells were first activated by incubation with Mg^2+^ (2 mM, 30 min at 20 °C). Adhesion was then determined by incubation with ICAM-1 beads (30 min at 37 °C) and analysis by cytometry (3 replicates for each condition.) Results were normalized and compared to untreated controls (dashed line) by one-way ANOVA (*, p ≤ 0.05; **, p ≤ 0.005; ***, p ≤ 0.0005; ****, p < 0.0001). Error bars are shown as standard deviation.

The pH optimum of hNEU enzymes is acidic due, which may suggest that they are primarily active in the lysosomal compartment. However, it has it has been suggested that hNEU enzymes may be active at the plasma membrane through the assistance of Na+/H+ exchangers, such as NHE1.^29,39^ Small molecule inhibitors of NHE1 are available, and we decided to test the effects of cariporide (CAR) in our adhesion assay.^40^ CAR was dissolved in DMSO and compared with a DMSO vehicle control. Interestingly, CAR alone reduced LFA-1 adhesion below the resting state, and CAR treatment after MgCl2 activation was significantly reduced relative to controls. These findings are consistent with NHE1 acting to enhance hNEU activity, but do not rule out other mechanisms for NHE1 effects on LFA-1 adhesion.

We next determined that CAR only affected LFA-1 adhesion at 50 – 100 nM, while higher concentrations had little or no effect (**Figure 6a**). We hypothesized that if NHE1 is acting upstream of hNEU, CAR activity should be blocked by hNEU inhibitors. To test this, we performed a titration of the NEU1 inhibitor CG333000 in the presence of CAR (**Figure 6b**). Results were normalized to vehicle treatment alone (DMSO). While low concentrations of the NEU1 inhibitor (10 μM) did not block the increased adhesion from CAR, higher concentrations (≥100 μM) ablated the effects of CAR. When we analyzed the effects of these conditions on cellular glycosylation, we observed that treatment with CAR induced increased diCBM40 (∼ 5-fold) and slightly decreased PNA staining (**Figure 7**). When CAR treatment was combined with the NEU1 inhibitor CG33300, we observed the largest increase in diCBM40 staining in this study. In contrast, PNA staining was no different from control under combined CAR and CG33300 treatment. We also observed that MgCl_2_ and DMSO treatments were sufficient to increase diCBM40 staining and decrease PNA staining. We note that previous reports have found that CAR may activate lysosomal exocytosis,^39^ and it is possible that this could account for increased diCBM40 staining. However, this mechanism would not be expected to be enhanced by NEU1 inhibition. Furthermore, if exocytosis was the only operative mechanism, then we would also expect some change in PNA staining to accompany this treatment since lysosomes are expected to contain galectin binding sites.^41^ As a result, we favor the hypothesis that NHE1 helps to maintain normal hNEU activity at the plasma membrane, and that combined inhibition of NHE1 and hNEU disrupts sialic acid turnover.

**Figure 6:**
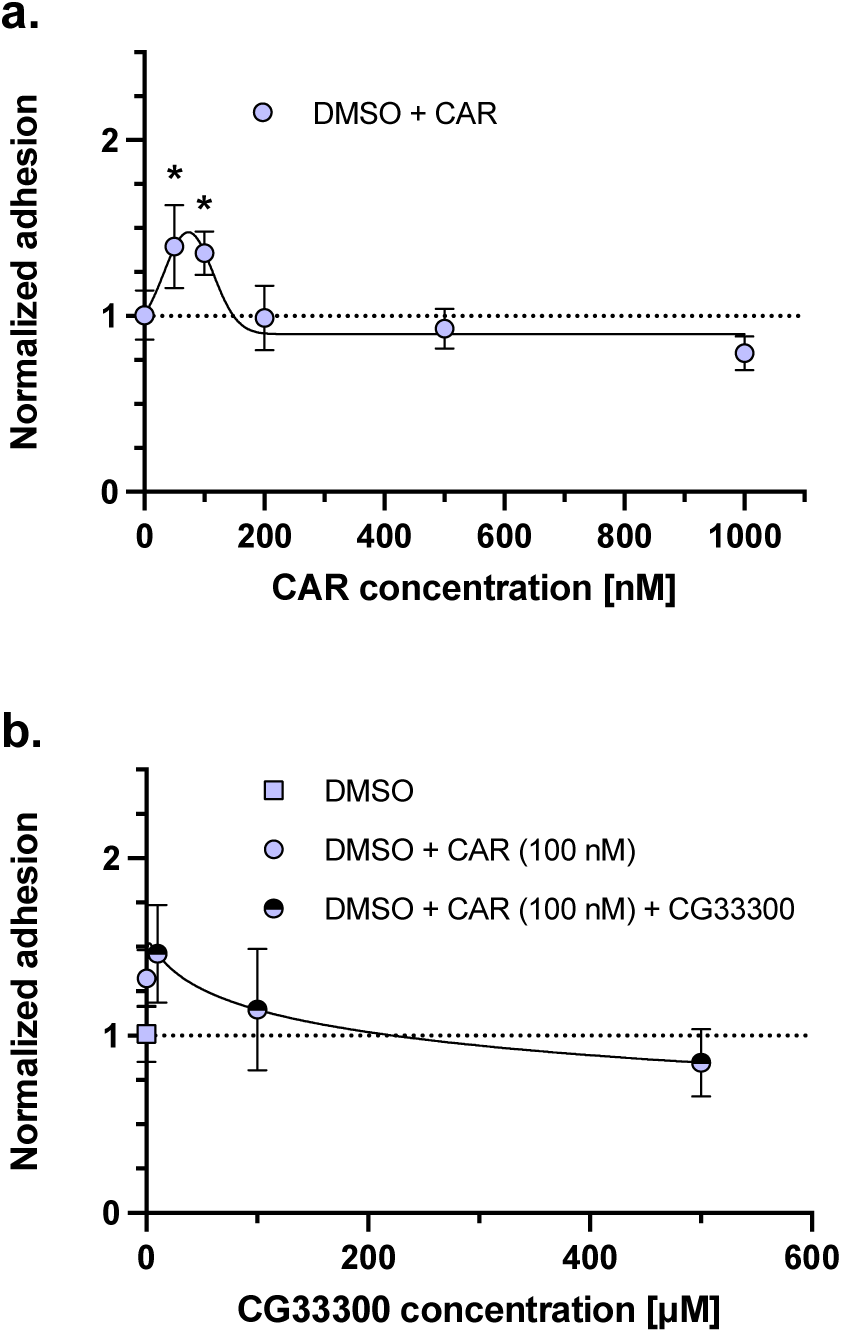
Effects of cariporide and a NEU1 inhibitor on LFA-1–ICAM-1 adhesion. (**a**) Cells were treated with cariporide at the indicated concentrations (37 °C for 30 min in 0.001% DMSO). Adhesion was then determined by incubation with ICAM-1 beads (30 min at 37 °C) and analysis by cytometry (4 replicates for each concentration.) Results were normalized and compared to untreated control (dashed line) by one-way ANOVA (*, p ≤ 0.05). Error bars are shown as standard deviation, and the data were fit to a gaussian distribution to guide the eye. (**b**) Jurkat cells were treated with DMSO (0.0001%) or CG33300 as indicated, followed by cariporide (100 nM at 37 °C for 30 min in 0.0001% DMSO). Adhesion was then determined by incubation with ICAM-1 beads (30 min at 37°C) and analysis by cytometry (4 replicates for each concentration.) Results were normalized and compared to untreated control (dashed line) by one-way ANOVA. Error bars are shown as standard deviation.

**Figure 7:**
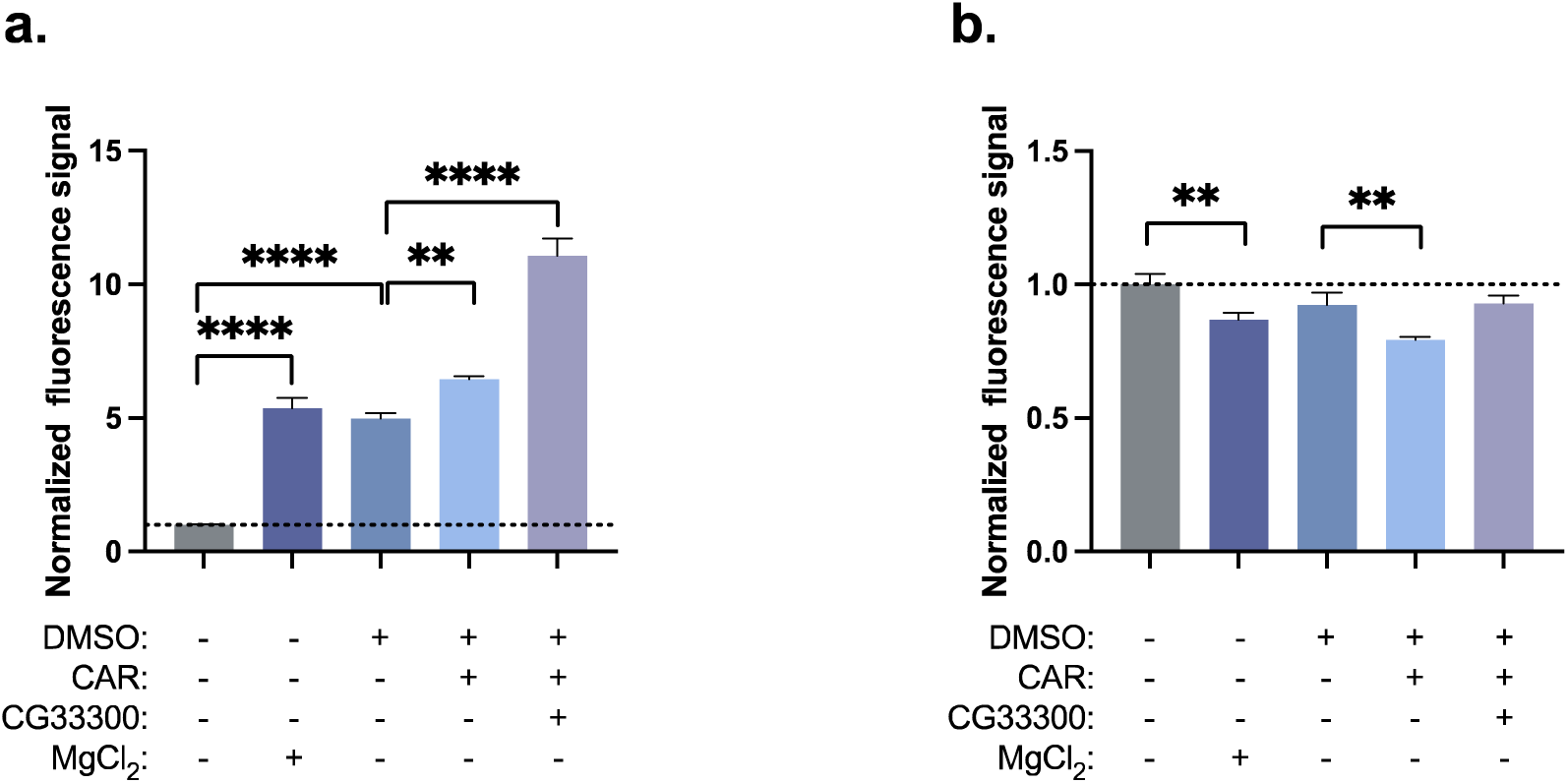
Effect of activation, cariporide, and NEU inhibitor treatment on cell glycosylation. Jurkat cells were treated as indicated. Treatment with buffer or the NEU1 inhibitor was performed first (CG33300, 100 µM at 37 °C for 3 hrs), followed by addition of cariporide (100 nM of CAR in 0.0001% DMSO). Where indicated, cells were activated by incubation with Mg^2+^ (2 mM, 15 min at 20 °C) before incubation with ICAM-1 beads. Cells were then stained with (**a**) diCBM40-Alexa Fluor647 or (**b**) PNA-Alexa Fluor647 (30 min on ice). Staining was determined by flow cytometry. Results were normalized and compared to untreated controls (dashed line) by one-way ANOVA ( **, p ≤ 0.005; ****, p < 0.0001). The mean of three replicates is shown for each point, and error bars are standard deviation.

### LFA-1–ICAM-1 adhesion is modulated by hNEU in PBMC

Up to this point, we had performed all experiments in a cultured T cell model, and we considered that a primary leukocyte model should be used to confirm our key findings. We obtained peripheral blood mononuclear cells (PBMC) from healthy donors and tested them in our LFA-1–ICAM-1 adhesion assay (**Figure 8**). The cells demonstrated increased adhesion on activation with MgCl_2_ treatment as expected. Importantly, we found that treatment of resting PBMC with NEU1 inhibitor CG33300 increased adhesion. We confirmed that OC, which had no activity in Jurkat cells, also had no effect on the adhesion of PBMC. The lack of an effect for hNEU inhibitors on activated cells may suggest that turnover of sialoglycans in activated PBMC involves other mechanisms.

**Figure 8:**
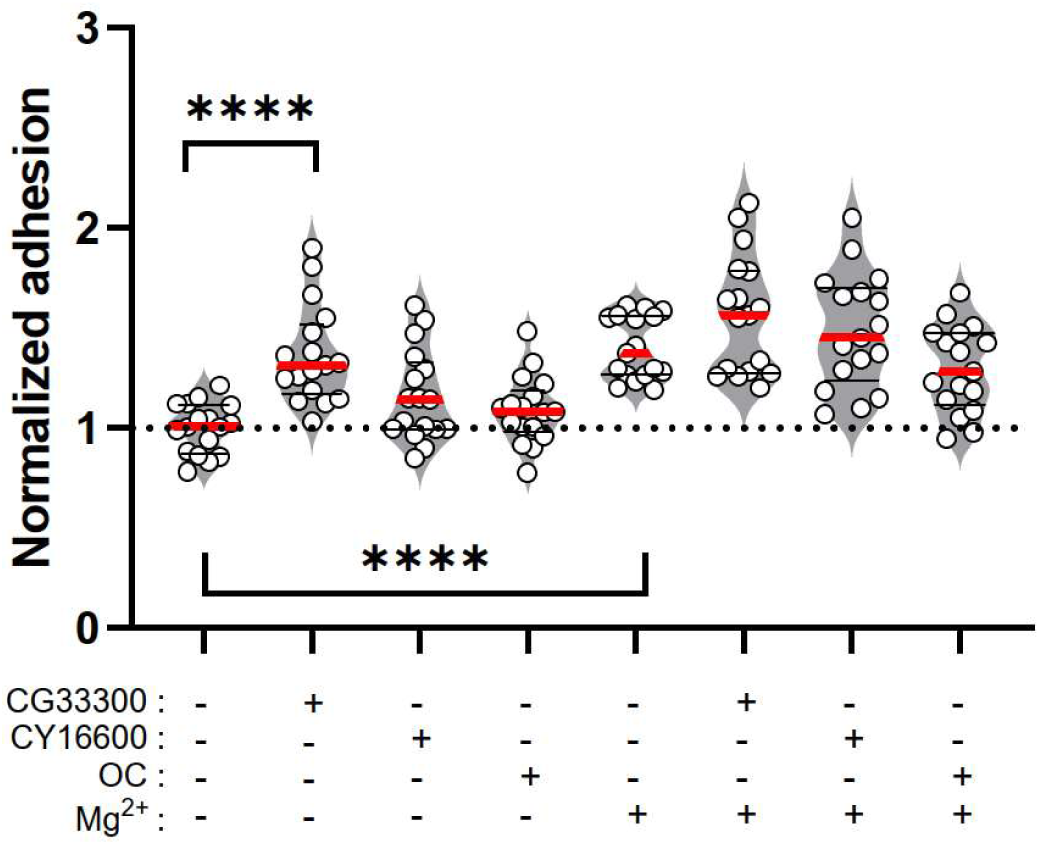
Effects of hNEU inhibition on LFA-1–ICAM-1 adhesion in PBMC. PBMC were collected from three healthy donors and used for LFA-1–ICAM-1 adhesion assays. Cells were treated with CG33300, CY16600, and OC (100 µM at 37 °C for 3 hrs). Where indicated, cells were activated by incubation with Mg^2+^ (2 mM, 15 min at 20 °C) before the adhesion assay. Adhesion was then determined by incubation with ICAM-1 beads (30 min at 37 °C) and analysis by cytometry (5-6 replicates for each condition over three experiments.) Results were normalized and compared to untreated controls (dashed line) by one-way ANOVA (****, p < 0.0001). The mean of each condition is shown by a red line, and error bars shown are standard deviation.

## Conclusions

This study has advanced our understanding of the role of hNEU isoenzymes in regulating leukocyte adhesion. Based on our findings, we demonstrated that hNEU can regulate firm adhesion by modulating the glycosylation of distinct and specific targets on lymphocytes, with NHE-1 assisting in hNEU activity. However, combined inhibition of NHE-1 and hNEU was found to abolish these regulatory effects. Furthermore, the interaction between LFA-1 and ICAM-1 is mediated by conformational changes in LFA-1, enhanced by Mg^2+^ stimulated transition to a high-affinity state. In a T cell model, hNEU1 and hNEU4 play suppressive roles in both LFA-1 activated and static adhesion, while hNEU3 exhibits a negative effect exclusively in the resting state. Similarly, in PBMCs, we find that hNEU1 maintains a consistent suppressive role in adhesion, particularly when LFA-1 is in the resting state. These findings highlight that hNEU isoenzymes are promising therapeutic targets for disease treatment, and these selective inhibitors have the potential to serve as anti-inflammatory drugs.

## Acknowledgements

This work was supported by the Natural Sciences and Engineering Research Council of Canada (NSERC, RGPIN 2026-05657), the Canadian Glycomics Network, and the National Institutes of Health (R01-HL153264). BARB acknowledges support from an NSERC CGSD. We would like to thank Prof. L. Mahal (U Alberta) for providing diCBM40-Alexa Fluor647; Prof. J Acker and Sanaz Hemmatibardehshahi (U Alberta) for assistance with donor sample collection; and Chuanhao Peng and Dr. Chih-Lan Lin for helpful discussions.

## Materials & Methods

### Cell Culture

Jurkat cells (clone E6-1; ATCC) were maintained in RPMI 1640 medium with 10% fetal bovine serum (FBS), 1.25 µg mL^-1^ amphotericin B, 50 units mL^-1^ penicillin, and 50 µg mL^-1^ streptomycin at 37 ℃ with 5% CO_2_ to 1 x 10^6^ cells mL^-1^. Cells were prepared for experiments by centrifugation (300 rcf, 2 min) and resuspension in HBS buffer (20 mM HEPES, 150 mM NaCl, 2 mM CaCl_2_, pH 7.4) to 1 x 10^6^ cells mL^-1^.

Peripheral blood mononuclear cells (PBMC) were isolated from 7 – 8 mL donated whole blood of healthy donors (UAlberta HREB Protocol #Pro0016491). The sample was diluted 1:1 with sterile PBS to 15 mL. The suspension was gently overlaid on 10 mL of Histopaque-1077 (ficoll density gradient medium, 1.077 g mL^-1^; Sigma-Aldrich) and centrifuged (1000 rcf, 20 min). The buffy coat layer was carefully transferred to a fresh tube and washed with RPMI medium twice after centrifugation (400 rcf, 10 min). The cell pellet was resuspended in RPMI medium (5 mL) and transferred to a T-25 flask, and incubated overnight (37 ℃, 5% CO_2_). After 24 hrs, the cells were removed from the T-25 flask, washed, resuspended, and diluted to 1 x 10^6^ cell mL^-1^ in HBS buffer.

### Generation of Jurkat NEU3 Knockdown clones

Two sgRNA templates targeting 1000 bp from the first and last exons of the NEU3 gene were cloned into the 2X_pX458_pSpCas9(BB)-2A-GFP plasmid, following previously established protocols.^25–27^ The plasmid was transfected into Jurkat T cells by electroporation. 48 h after transfection, single GFP positive cells were sorted into 96 well plates. Single-cell colonies were expanded, and deletions were screened by PCR with primers designed to detect the WT and deleted NEU3 gene. All colonies showed heterozygous deletion. One colony was selected and resubjected to plasmid transfection and single-cell sorting. Clones were confirmed by PCR and expression was determined using western blotting. SgRNA were designed in *Benchling* and 2X_pX458_pSpCas9(BB)-2A-GFP was a gift from Alexander Meissner (Addgene plasmid, RRID:Addgene_172221).^27,42^

### Labelling of carboxylate microspheres with ICAM-1

Fluorescent carboxylate-modified microspheres (1 μm; Invitrogen) were handled in the dark. Recombinant human ICAM-1 Fc chimera protein (R&D Systems) was used as provided by the manufacturer. To label beads with ICAM-1, beads (2 μL) were activated with a fresh mixture of EDCI-HCl and NHS (1 mL, 1 mM final concentration, 4:1 stoichiometry) for 30 min. The activated beads were washed by centrifugation (19,000 rcf, 5 min; 5000 rcf, 5 min) and resuspended in MES buffer (50 mM, pH 6.0) containing 4 - 8 μg of ICAM-1 Fc chimera protein or MES buffer alone as a negative control. The bead suspension was incubated at room temperature for 2 h, followed by centrifugation (5,500 rcf, 20 min), and resuspension in ethanolamine (100 mM, pH 8.0) for 1 h to quench the activated beads. Beads were then washed with PBS containing 1% BSA (200 μL) by centrifugation (3 times, 20,000 rcf, 10 min). The beads were centrifuged a final time (5,000 rcf, 5 min) and resuspended in HBS with 0.1% BSA (500 μL) and sonicated in an ice water bath for (30 min), diluted to 1 mL in HBS buffer and stored in the dark until used in experiments. ICAM-1 beads were used within 24 hrs of preparation.

### LFA-1–ICAM-1 cytometry assay

Before the adhesion assay, cells were treated with inhibitors and conditions as indicated. Inhibitors of hNEU were typically used at 100 μM (CG33300, CR96300, CY16600, DANA, ZAN, OC), and incubated with cells (500 μL, 1 x 10^6^ cells mL^-1^) at 37 ℃ for 3 hrs. Cells were either activated with 2 mM MgCl_2_ at RT for 15 min or untreated (RT 15 min), and then incubated with a suspension of ICAM-1 beads (200 μL of beads with 500 μL of cells at 1×10^6^ cells mL^-1^) at 37 ℃ for 30 min. Phorbol 12-myristate 13-acetate (PMA) was used to activate cells (200 ng mL^-1^ in MQ H_2_O with 0.04% DMSO; ThermoFisher). Cells were then immediately analyzed by flow cytometry with a BD Accuri C6 flow cytometer without any wash steps.

Before analysis, samples of untreated control cells were used to identify the gate (P1) for cells using forward scattering (FSC) versus sideward scattering (SSC; **Figure S1**). Labelled cells were counted after P1 gating using FSC vs. fluorescence (FL4) to analyze LFA-1 ICAM-1 adhesion (**Figure S2**). The resulting plot was divided by quadrants, with a cutoff of 10^4^ for fluorescence intensity. Signals in the upper-right quadrant (**Figure S3**) indicated cells with ICAM-1 beads bound. The background binding of blank beads (without ICAM-1) with cells was used as the blank. Adhesion was then calculated using the following equation:

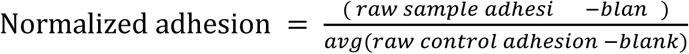

### Inhibitors and reagents

For treatment of cells with BIRT377 (R&D Systems) and Cariporide (CAR, R&D Systems), the compounds were first dissolved in DMSO and diluted into HBS buffer (0.01% final concentration of DMSO). Antibody TS1/22 (3.6 µg mL^-1^, ThermoFisher) was diluted in MQ H_2_O before cell treatment. Inhibitors of hNEU enzymes were prepared as previously reported, and all compounds were used as the free carboxylate.^20,22,23,43^ Zanamivir (ZAN) was obtained from Biosynth and used as provided. Lectin stains used were diCBM40-Alexa Fluor647 (2 µg mL^-1^; a generous gift of Dr. L Mahal) and PNA-Alexa Fluor647 (5 µg mL^-1^; Thermofisher). Cells were incubated with the lectins on ice in the dark for 30 min and analyzed by flow cytometry.

Oseltamivir carboxylate (OC) was prepared by hydrolysis of oseltamivir (Biosynth Carbosynth). A sample of oseltamivir (20 mg, 0.05 mmol) was dissolved in methanol, and potassium carbonate was added (96.6 mg, 0.7 mmol). The reaction was stirred at rt for 2h. After completion, the solution was neutralized with Amberlite IR 120 (H^+^). The suspension was left stirring for 30 min at room temperature, followed by filtration. The filtrate was concentrated under vacuum, and then the product was purified by reverse-phase chromatography to give OC.

## Contributions

YF: performed cell culture and adhesion experiments, developed protocols, analyzed data, and wrote the manuscript

BARB: prepared and characterized Jurkat NEU3 knockdown clones

VC: performed cell adhesion experiments on Jurkat WT and NEU3 knockdowns EGC: prepared OC and CG33300

MR: prepared CR96300

CWC: conceived of study, managed research, obtained funding, wrote manuscript

