## Supporting information for "Human neuraminidase effects on LFA-1–ICAM-1 adhesion"


**Table of Contents:**


Scheme S1: Structures of inhibitor compounds used in this study ... S2

Figure S1: FSC vs SSC for Jurkat cells (untreated) ... S3

Figure S2: FSC vs FL4 for Jurkat cells (untreated) ... S3

Figure S3: FSC vs FL4 for Jurkat cells with ICAM-1 beads ... S4

Figure S4: The effect of volume ratio of ICAM-1 beads to PBMC ... S4

Figure S5: Expression of NEU3 is reduced in Jurkat NEU3 knockdown cells. ... S5

Figure S6: Quantification of LFA-1 expression in Jurkat NEU3 KD. ... S6

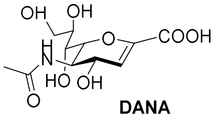


**DANA**

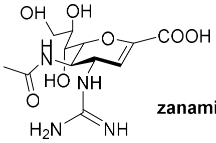


**zanamivir (ZAN)**

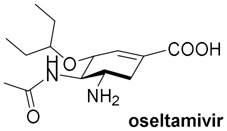


**oseltamivir carboxylate (OC)**

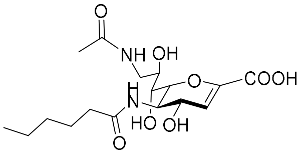


**GTL-III-32B**
**CG33300 (17f)**
**NEU1 50 nM (330X)**

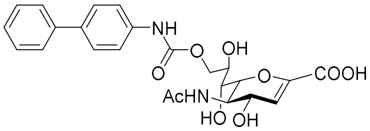


**CR96300**
**NEU3 300 nM (>500X)**

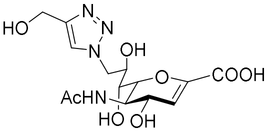


**C9-4HMT-DANA**
**CZ16600 (6)**
**NEU4 30 nM (500X)**

**Scheme S1: Structures of inhibitor compounds used in this study**

Inhibitors are labelled with their compound numbers, as well as the compound numbers used in the original report.

**S1**

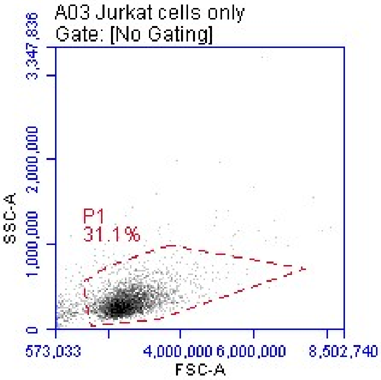



**Figure S1: FSC vs SSC for Jurkat cells (untreated)**

The raw plot from flow cytometer C6 with forward scattering against sideward scattering for Jurkat cells only.

**S2**

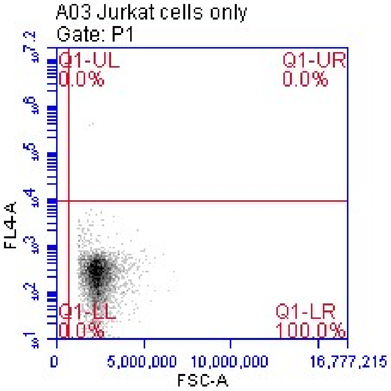



**Figure S2: FSC vs FL4 for Jurkat cells (untreated)**

The raw plot from flow cytometer C6 with forward scattering against fluorescence channel for Jurkat cells only. Gated in P1 which is cell positions.

**S3**

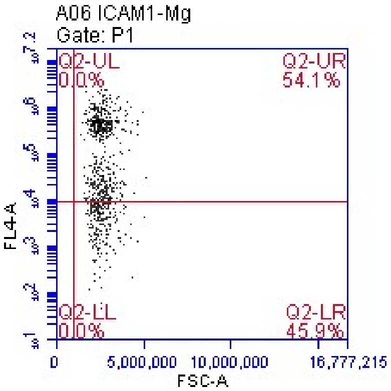


**Figure S3: FSC vs FL4 for Jurkat cells with ICAM-1 beads**

The raw plot from flow cytometer C6 with forward scattering against fluorescence channel for an analyzed sample. Gated in P1 which is cell positions.

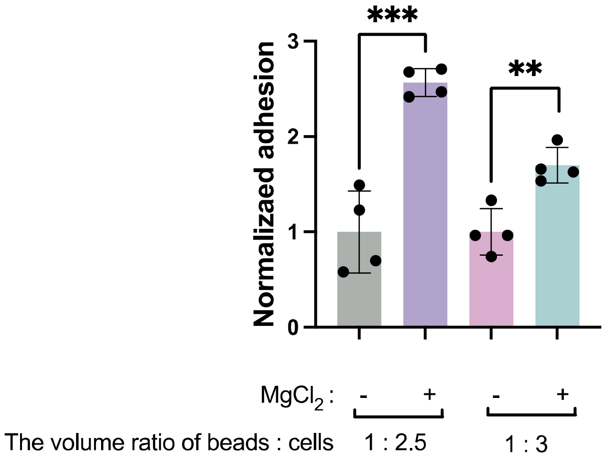


**Figure S4: The effect of volume ratio of ICAM-1 beads to PBMC**

Activated half of PBMC with 2 mM $Mg^{2+}$. Incubated cells with ICAM-1 beads with different ratio. Following measured LFA-1 ICAM-1 adhesion by flow cytometer C6, 4 replicates. Analyzed results by student’s t-test to determine p values: $p \leq 0.005$(**), $p \leq 0.0005$ (***). Error bars are standard deviation (SD).

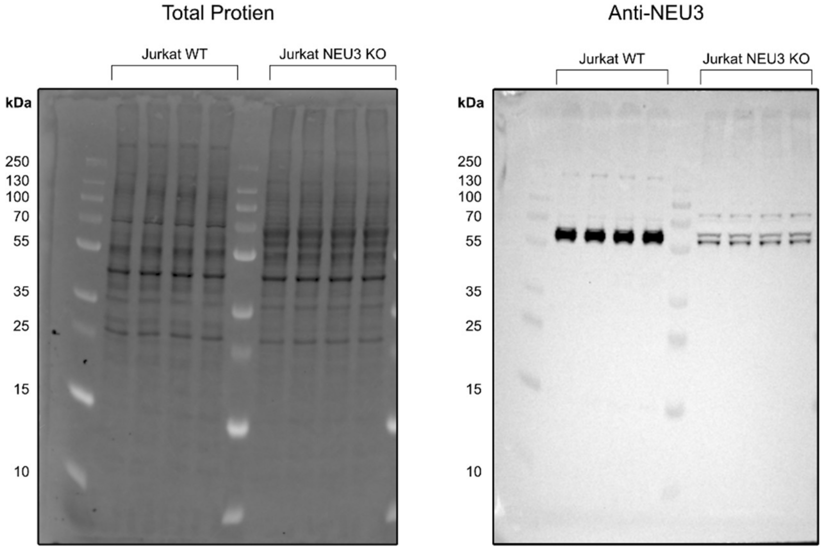


**Figure S5: Expression of NEU3 is reduced in Jurkat NEU3 knockdown cells.**

Western blotting with total protein normalization was repeated on colonies showing reduced NEU3 expression in quadruplicate. NEU3 KD clones show reduced NEU3 protein expression by western blotting (Thermofisher 27879-1-AP; with Thermofisher 31462 Goat-anti-Rabbit polyclonal conjugated to HRP as a secondary). Densitometry shows the NEU3 KD has 33 ± 3% expression relative to WT. Total protein normalization was carried out in *ImageJ* by integrating individual plotted lanes with built in gel analysis function.

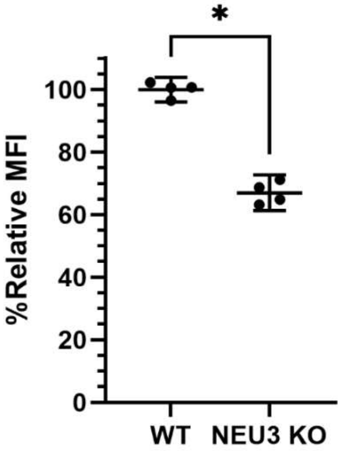


**Figure S6: Quantification of LFA-1 expression in Jurkat NEU3 KD.**

Changes in LFA-1 Expression was accessed by staining WT and NEU3 KO Jurkat cells with Alexa647 conjugated anti-CD11a antibody (Clone: TS2/4) and analyzing by flow cytometry. Jurkat NEU3 KD cells have 67 ± 4% expression of LFA-1 relative to WT cells. Percent relative median fluorescence intensity for flow cytometry data was calculated by subtracting unstained control and then normalizing all data points to the average of the WT samples.
